# *Cryptokoinomonas orifelis* gen. nov., sp. nov., a pigment-forming bacterium isolated from the oral cavity of a domestic cat

**DOI:** 10.64898/2026.12.23.776514

**Authors:** Harriet S. Wilson, Marina E. De León, Jonathan A. Eisen

## Abstract

A bacterial strain forming diffusible brown pigment was isolated from the oral cavity of a domestic cat. Designated HSC-16F19^T^, the strain was affiliated with the family *Neisseriaceae*, shared 97.41% or lower 16S rRNA gene sequence identity with characterized forms, and >99% identity with homologs from three feline oral microbiome taxa. HSC-16F19^T^ is Gram-negative, non-motile, facultatively anaerobic, bacilli, with optimum growth at 0.5% NaCl, 37 °C and pH 7–8. Weak anaerobic growth occurs after 12 days. HSC-16F19^T^ is oxidase and catalase-positive, capable of glucose fermentation, starch hydrolysis and nitrate reduction. The most common fatty acids are 18:1 ω7c, 16:0, and 16:1 ω7c; most abundant polar lipids are diphosphatidylglycerol, phosphatidylethanolamine and phosphatidylglycerol; predominant respiratory ubiquinone is Q-8, and most abundant polyamines are cadaverine, and putrescine. The HSC-16F19^T^ genome is 2.65 Mbp, is predicted to have 2,608 genes, three CRISPR arrays, one plasmid, six provirus regions and a G + C content of 57.10%. It shares <24% digital DNA-DNA hybridization with *Neisseriaceae* type strains, plus a maximum of 75.43% average amino acid identity, 61.04% conserved proteins, 79.28% average nucleotide identity (ANI), and 77.12% ANI based on the BLAST algorithm with described *Neisseriaceae*. Searches of metagenome data sets in the Sequence Read Archive using the Branchwater Genome Query revealed reads from related *Neisseriaceae* in some metagenomes shared 94% containment ANI with HSC-16F19^T^. Kaiju taxonomic analysis and ANI comparison identified a metagenome assembled genome from sheep saliva representing an organism in the same genus as HSC-16F19^T^. As the above, plus genome-based phylogenetic trees, indicate no close relationship between HSC-16F19^T^ and any established *Neisseriaceae* genera, we here propose to classify our genome as representing the novel genus *Cryptokoinomonas* with the type species *Cryptokoinomonas orifelis* gen. nov., sp. nov. The type strain is HSC-16F19^T^ (=DSM 112024^T^ = NRRL B-65578^T^).

## Introduction

The family *Neisseriaceae*, within the order *Neisseriales* and class *Betaproteobacteria*, includes eighteen genera with validly published and correct names in the List of Prokaryotic names with Standing in Nomenclature (LPSN) [1]. Although *Neisseria gonorrhoeae* and the closely related *N. meningitidis*, both members of the type genus, are well-recognized human pathogens, most *Neisseriaceae* species are not known to cause disease. They have been isolated from diverse environments, including human sputum, honeybee guts, rectal and egg contents of pika and geese, lake and tap water, a hot spring, and a karst cave [2]. Many are host-associated with the oral cavities of animals being rich sources; novel species have been isolated from the mouths of dairy cows [3], sheep [4], a house mouse [5], a dog [6], and sea lions [7], along with bite wounds from dogs [8,9], cats [10], and a kinkajou [11].

Most, if not all, *Neisseriaceae* are naturally transformable; they carry well-documented DNA uptake sequences (DUS) and engage extensively in horizontal gene transfer (HGT) [12]. Frequent recombination events have complicated *Neisseriaceae* classification and investigations using single genes, including 16S rRNA, have sometimes failed to clearly resolve species boundaries [13]. Multiple taxa have been reclassified [14,15], or proposed for reclassification [16], as genome data have accumulated. Genome-based approaches, including phylogenomic analysis of conserved core genes [14], digital DNA-DNA hybridization (dDDH) [17], average amino acid identity (AAI) [18], percentage of conserved proteins (POCP) [19], average nucleotide identity (ANI) using the microbial species identifier (MiSI) method [20], ANI using the BLAST algorithm (ANIb) [21] and application of the Genome Taxonomy Database-Toolkit (GTDB-Tk) framework [22], now provide more reliable criteria for defining genus and species boundaries within the *Neisseriaceae*.

Many bacteria produce melanins, dark pigments protective against oxidative stress and ultraviolet (UV) radiation [23]; however, until now, melanin biosynthesis has not been attributed to *Neisseriaceae*. Two types of melanin are commonly reported, eumelanins (black to brown) made via a pathway involving tyrosinase, dihydroxyphenylalanine (DOPA) and dopaquinone, and pyomelanins (brown to red-brown), made from tyrosine via homogentisic acid (HGA) [24]. HGA biosynthesis requires the conversion of L-tyrosine to 4-hydroxyphenylpyruvate (4-HPP), a step catalyzed by different enzymes in different organisms [23–26]. Next, the enzyme 4-hydroxyphenylpyruvate dioxygenase catalyzes the conversion of 4-HPP to HGA. When HGA is not degraded by homogentisate 1,2-dioxygenase (HmgA), it accumulates, auto-oxidizes and forms benzoquinoneacetic acid (BQA); this self-polymerizes to form pyomelanin [25]. Because brown pigment synthesis can involve different pathways, visualization alone cannot identify pigment type; biochemical and genomic evidence is required [27].

In this study, we characterized HSC-16F19^T^, a pigment-forming bacterium isolated from the oral cavity of a domestic cat. Our multifaceted approach combined genome-based phylogenetic analyses with phenotypic and chemotaxonomic characterization. To assess whether organisms closely related to HSC-16F19^T^ exist in other hosts, we also examined oral microbiome 16S rRNA gene datasets and selected metagenomes for related sequences. Based on the data presented, we propose that strain HSC-16F19^T^ represents a novel species within a new genus of the family *Neisseriaceae*.

## Materials and Methods

### Ethical Approval

This study was reviewed by the UC Davis Institutional Animal Care and Use Committee (IACUC) and determined to be exempt from the requirement for submission of an animal care and use (ACU) protocol for the following reasons: 1) the animal was not institutionally owned; 2) no disease was induced and no health problem was created in the animal; 3) the procedure performed on the animal was the same as that performed by a veterinarian, pet owner or farmer/rancher on their own animal; and 4) the project was not federally funded.

### Isolation, Preservation and Metabolic testing

A pigment-forming bacterium obtained from the oral cavity of a domestic cat was isolated at Sierra College (38°47’26”N, 121°12’48”W) in 2019. The sterile cotton swab used for sampling was streaked over ¼ the surface of a brain heart agar (BHA) plate, and the inoculum was then diluted using a sterile wire loop. Following incubation at 37 °C for 48 hours, the plate was examined visually and cultural characteristics recorded. An isolated colony surrounded by coffee-brown pigment was subcultured on BHA and incubated for 24 hours at 37 °C. After visual inspection confirmed the subculture had consistent morphology, it was designated strain HSC-16F19^T^ and samples were cryopreserved as glycerol stocks with a final concentration of 20% at −80 °C. Additional subcultures were grown in brain heart infusion (BHI), on blood agar plates, and were submitted to the Deutsche Stammsammlung fȕr Mikroorganismen und Zellkulturen (DSMZ), and Northern Regional Research Laboratory (NRRL), the U.S. Agricultural Research Service Culture Collection.

Cell morphology was determined using light microscopy with cells taken from BHA and prepared using nigrosin indirect staining [28]. Gram staining and KOH testing were performed as previously described [29]. Motility was observed in wet mounts magnified 450x and determined through stab inoculation of sulfide, indole, motility medium (SIM) as described [30]. Metabolic tests performed at Sierra College were conducted as described [31], and included catalase, oxidase, oxidation/fermentation (O/F) with glucose, methyl-red-Voges-Proskauer (MR-VP), nitrate reduction, nitrite reduction, citrate utilization, hydrolysis of starch, urea, gelatin and esculin, plus indole and hydrogen sulfide formation in SIM medium.

Additional analyses were conducted through DSMZ Services (https://www.dsmz.de/services/microorganisms/microbiological-analysis). These included API ZYM and API NH strips that were inoculated and evaluated according to the manufacturer (bioMe’rieux), and determination of additional phenotypic characteristics. NaCl tolerance was determined in BHI containing 0.5, 1, 2, 3, 4, 5, 6, 7, 8 and 9% NaCl (w/v). BHI was also used to determine pH tolerance with pH adjusted to 3, 4, 5, 6, 7, 8, 9 and 10, plus temperature preferences with increments of 4, 10, 16, 22, 28, 37, 40 and 45 °C. Oxygen requirements were determined through incubation of strain HSC-16F19^T^ in BHI under anaerobic conditions for twelve days. The incubation temperature used for all metabolic testing except temperature preference was 37 °C.

### Melanin biosynthesis

The coffee-brown pigment of HSC-16F19^T^ was analyzed through DSMZ Services. Brain heart infusion (BHI)/medium 215 (https://mediadive.dsmz.de/) containing 1 g/l L-tyrosine was inoculated with HSC-16F19^T^ and maintained at 37 °C for 14 days; non-inoculated culture medium served as a negative control. Pigment was extracted from 200 ml of culture following the protocol described [32], resolved in 1 M ammonium hydroxide (NH_4_OH) and compared to a synthetic pigment from Sigma-Aldrich (https://www.sigmaaldrich.com/DE/de/product/sigma/m8631). Absorbance spectra of isolated pigment, synthetic melanin and medium control were recorded in a range of 190-500 nm with a PerkinElmer Lambda 365+ UV-Vis spectrophotometer. Samples were also subjected to analysis via electrospray ionization mass spectrometry (ESI-MS) in positive ion mode after direct infusion into the ESI source using 10 mM NH_4_OH and acetonitrile (1:1) as solvent.

### Chemotaxonomic analyses

Chemotaxonomic analyses of HSC-16F19^T^ were conducted through DSMZ Services (https://www.dsmz.de/services/microorganisms/biochemical-analysis), with cultures grown aerobically for 24 hours at 37 °C using BHI/medium M215 or medium M693 (https://mediadive.dsmz.de) for matrix-assisted laser desorption/ionization time-of-flight (MALDI-Tof) analysis. Cellular components analyzed included fatty acids, polar lipids, respiratory quinones, and polyamines. MALDI-Tof analysis was completed using the Bruker Daltonik MALDI Biotyper. Details of analyses are provided in **S1 Text**.

### 16S rRNA gene sequencing and phylogeny

Preparation of chromosomal DNA for 16S rRNA gene sequencing was performed using a boil and beat method; polymerase chain reaction (PCR) amplification utilized the primers 8-forward and 1530-reverse as described [31]. Following agarose gel electrophoresis and visualization, PCR products were purified using Qiagen DNA purification kits. Sanger sequencing was performed on an ABI 3730 Capillary Electrophoresis Genetic Analyzer and ABI BigDye Terminator v3.1 chemistry at the UC Davis DNA Sequencing Facility, Davis, California. Sequencing primers included the PCR primers listed plus Internal 533-forward and 907-reverse [31]. Four nucleotide sequences were copied to a text file, reverse complements were “flipped”, overlaps deleted, and sequences were concatenated. The resulting 16S rRNA gene (1532 bp) was submitted to DDBJ/ENA/GenBank under accession number MT586124.1. Later, whole genome sequencing provided a longer (1541 bp) 16S rRNA gene and the DDBJ/ENA/GenBank entry was updated. The 1541 bp sequence was compared with those from other *Neisseriaceae* in seven National Center for Biotechnology Information (NCBI) databases using the Basic Local Alignment Search Tool (BLAST) for nucleotides (BLASTn) [33].

As HSC-16F19^T^ was isolated from a feline oral cavity, a search for closely related 16S rRNA gene sequences was initiated, and PacBio HiFi reads generated by circular consensus sequencing (CCS) from 238 feline oral microbiome samples from thirty-two cats [34] were downloaded from the NCBI Sequence Read Archive (SRA) using the SRA-Toolkit (prefetch and fasterq-dump) [33]. To facilitate the workflow, reads were grouped by mouth regions sampled and by healthy cats vs. cats with stomatitis, periodontitis or tooth resorption. Twenty-seven FASTQ datasets were concatenated, converted to FASTA format using *seqtk* (https://github.com/lh3/seqtk), formatted as BLASTn databases using *makeblastdb* [33,35], and queried with the HSC-16F19^T^ 16S rRNA gene (MT586124.2) using BLASTN 2.16.0+ locally. The 16S rRNA gene sequences from three feline-sublingual taxa sharing >99% identity with the query were then incorporated into a set of representative *Neisseriaceae* 16S rRNA gene sequences obtained through NCBI BLASTn searches or acquired from selected genomes within the Bacterial and Viral Bioinformatics Resource Center (BV-BRC) [36]. All 16S rRNA gene sequences were combined into a single FASTA file, and an alignment was generated using MAFFT v7.526 locally [37], with default settings. Alignments were examined and duplicate sequences plus those <1530 bp were removed. Nucleotides “overhanging” at the 3’ and 5’ regions of the alignment were trimmed from a few sequences to form the final alignment (**S2 Dataset**). Phylogenetic trees (with 1000 bootstrap replicates and 1000 SH-like approximate likelihood ratio tests) were then inferred from this alignment using iQTree2 locally (iqtree-3.0.1-macOS) with the following settings “--alrt 1000 -B 1000 -m MFP -T auto --runs 5”. The final version of the tree graphic was prepared using Adobe Illustrator v29.3.1.

### Genome processing and search for melanin biosynthesis

Chromosomal DNA for genome sequencing was prepared using single colonies of strain HSC-16F19^T^ subcultured in 5 ml aliquots of BHI and incubated for 24 hours on an orbital shaker at 37 °C. DNA was extracted using Qiagen DNeasy Blood and Tissue kits following manufacturer instructions. Resulting DNA samples were quantified using a Qubit Fluorometer and submitted to the US Department of Energy, Joint Genome Institute (JGI), as part of the Genomic Encyclopedia of Bacteria and Archaea (GEBA VI): Functional Genomics of Type Strains project, for whole genome sequencing. At JGI, an Illumina paired-end library with average insert size of 300 bp was constructed and sequencing was performed on an Illumina NovaSeq 6000 using NovaSeq XP v1.5 reagent kits (Illumina), following a 2 × 150 indexed run protocol. The assembly methodology was SPAdes v. 3.15.2 [38], completeness and contamination were evaluated using CheckM2 [39], and annotation was performed through the Integrated Microbial Genomes & Microbiomes (IMG/M) Annotation Pipeline v. 5.0.23. IMG/PR the community plasmid resource [40], and IMG/VR v4 the viral resource [41] were used to predict plasmid and provirus content, respectively. To obtain a more complete 16S rRNA gene sequence, genome assembly and annotation were also completed within BV-BRC using the Comprehensive Genome Analysis (CGA) Service [42], the NCBI, SRA accession SRX13914902 and the option “reads not trimmed”.

Following literature searches, annotation and BLAST for proteins (BLASTp) [33] searches were conducted to determine the melanin biosynthesis potential of HSC-16F19^T^. Annotations were searched for proteins predicted to catalyze melanin biosynthesis reactions, with enzyme names and/or Kyoto Encyclopedia of Genes and Genomes (KEGG) Orthology ID numbers used as keywords within BV-BRC “Genomic Features” and IMG/M “function search” and “gene search” services. Enzymes targeted included tyrosinase/TYR, biosynthetic aromatic amino acid aminotransferase/TyrB, aspartate aminotransferase/AspC or AspAT, histidinol phosphate aminotransferase/HisC2, tyrosine aminotransferase/TAT, phenylalanine (histidine): pyruvate aminotransferase/ARO9, phenylalanine dehydrogenase/PDH, 4-hydroxyphenylpyruvate dioxygenase/HppD, and homogentisate 1,2-dioxygenase/HmgA. Homologs of enzymes were identified in other species where their functions had been verified through experimentation, and these were used as queries in BLASTp searches of HSC-16F19^T^. The relevant homologs were obtained from *Marinomonas mediterranea* MMB-1^T^ [43,44], *Enterovibrio nigricans* CAIM 661^T^ [45], *Aeromonas media* WS [26], *Escherichia coli* ATCC 11775^T^ [46], *Legionella pneumophila* 130b [47], and *Pseudomonas aeruginosa* PA14 [48]. Proteins used in BLASTp searches of HSC-16F19^T^ included TYR (WP_013663072 and WP_078754486.1), TyrB (WP_005332625.1), AspAT/AspC (WP_327741086), HisC2 (WP_044496843.1 and WP_062790299.1), HppD (WP_005332034.1, WP_346719553, and WP_202622613.1), and HmgA (WP_134315866.1). Note - the NCBI accession numbers in parenthesis above represent single, non-redundant protein sequences potentially annotated on many different RefSeq genomes from the same or different species.

### Metagenome analyses and phylogeny

For metagenome comparison, the Branchwater Metagenome Query (https://branchwater.jgi.doe.gov/) was used to compare HSC-16F19^T^ to a catalog of metagenome reads in the NCBI SRA as of March, 2022 [49]. Reads from five metagenomes showing 94% containment ANI (cANI) were identified, and imported into the US Department of Energy Systems Biology Knowledgebase (KBase). [50]. Within KBase these datasets were quality filtered, Illumina reads with Trimmomatic v0.39 [51], PacBio reads with Filtlong v.0.2.1 (https://github.com/rrwick/Filtlong), and assembled de novo, Illumina using MetaSPAdes v1.3.4 [52], PacBio using Flye v2.9.4 [53]. Resulting contigs were binned into metagenome-assembled genomes (MAGs) using MetaBAT2 v1.7 [54], and bin quality was assessed using CheckM v1.0.18 [55]. Medium and high-quality bins were selected based on completeness and contamination thresholds and extracted using BinUtil (https://github.com/kbaseapps/MetagenomeUtils); then selected metagenome-assembled genomes (MAGs) were annotated using RASTtk [56] to generate Genome objects. Annotated MAGs and the HSC-16F19^T^ isolate genome were combined into GenomeSets and inserted into Genome Taxonomy Database (GTDB)-based species trees using the KBase SpeciesTree workflow, which incorporates phylogenetically informative marker genes and automatically selects appropriate reference genomes for comparative placement.

Since the binning methods initially used were potentially unable to generate high quality MAGs for some taxa present (as indicated by taxonomic analyses reported in the SRA entries), the contigs generated from the animal metagenomes were also classified with Kaiju [57] using the Kaiju database nr_euk (https://github.com/bioinformatics-centre/kaiju). Three-hundred and twelve *Ovis* saliva contigs assigned to HSC-16F19^T^ (Kaiju database ID: 2910969) were extracted, merged into a bin, and compared to HSC-16F19^T^ using FastANI v1.34 [58]. This metagenome bin was designated *Ovis* saliva MAG1. Completeness and contamination of *Ovis* saliva MAG1 were determined with CheckM v1.0.18 [59] within KBase [60]. The *Ovis* saliva MAG1 was then deposited with Zenodo under DOI 10.5281/zenodo.18792636 (https://zenodo.org/records/18792636).

A genome-based phylogenetic tree was generated within BV-BRC using HSC-16F19^T^, *Ovis* saliva MAG1, and 70 predominantly type strain *Neisseriaceae* genomes accessed and evaluated through IMG/M [61] and/or BV-BRC. Seventeen of eighteen genera were included; *Aquella oligotrophica* was eliminated due to low coding sequence (CDS) count (2620) in comparison to HSC-16F19^T^ (CDS = 2775). Tree construction utilized the BV-BRC Bacterial Genome Tree Service which uses the Codon Tree pipeline to generate phylogenetic trees [62]. Both nucleotide and amino acid sequences of representatives from a defined number of single-copy BV-BRC Global Protein Families (PGFams) [63] were used to build alignments, and the tree was generated based on protein sequences aligned using MUSCLE and nucleotides of CDS aligned using the BioPython Codon_align function [64]. To infer evolutionary relationships, concatenated versions of all proteins and the encoding nucleotides were written to PHYLIP (PHYlogeny Inference Package) formatted files [65], and then partitions files for RAxML were generated describing the alignments in terms of the proteins (each amino acid and then the first, second and third codon positions). Support values were generated using 100 rounds of the “rapid” bootstrapping option of RAxML v.8.2.12 [66]. The final tree was based on alignments of 100 representatives of single-copy PGFams obtained from 73 genomes (*E. coli* strain DSM 30083 included as the outgroup). Six genomes lacked some of the orthologous genes/proteins (maximum count 97-99 in five, and 61 in *Ovis* saliva MAG1 which was 33.92% complete); missing genes/proteins were treated as gaps in the concatenated alignment. Tree graphics were generated using FigTree v1.4.3, Archaeopteryx.js 2.2.1.a1 and Adobe Illustrator v29.3.1. Patristic distances were calculated as the sum of branch lengths (expected substitutions per site) separating selected taxa.

### Genome Relatedness Indices - dDDH, AAI, POCP, MiSI, ANIb & GTDB Taxonomy

Digital DNA-DNA hybridization (dDDH) [17] between HSC-16F19^T^ and selected *Neisseriaceae* genomes was calculated via the Type (strain) Genome Server (TYGS) [1]. Genomes from *Paralysiella testudinis* 26B^T^, *Stenoxybacter acetivorans* DSM 19021^T^, and *Snodgrassella alvi* wkB2^T^ were manually selected for inclusion, as was *Ovis* saliva MAG1. TYGS dDDH values and confidence intervals were calculated using the recommended settings of the Genome-to-Genome Distance Calculator (GGDC) 4.0 [17,67]. Only results generated with GGDC formula d4, which is independent of genome length, were reported. Pairwise average amino acid identity (AAI) was calculated locally using EzAAI v1.2.4 [18] and proteins extracted from HSC-16F19^T^, *Ovis* saliva MAG1, *P. testudinis* 26B^T^, *S. acetivorans* DSM 19021^T^, *S. alvi* LMG 28360 and *Neisseria shayeganii* 871^T^. Percentage of conserved proteins (POCP) values were calculated for the same strain pairs using the formula POCP = [(C1 + C2) / (T1 + T2)] × 100, where C is the number of conserved proteins and T is the total protein count per genome [68] as predicted by Prodigal within EzAAI’s workflow. For genome comparison within IMG/M a version of the Microbial Species Identifier (MiSI) method using pairwise average nucleotide identity (ANI) was applied [20], and the HSC-16F19^T^ genome was compared to every *Neisseriaceae* species present. Also within IMG/M the GTDB taxonomy for strain HSC-16F19^T^ (domain through species) was accessed using the table provided, and recorded. Following this, in accordance with the rationale for genus demarcation proposed by Barco *et al.* [69], type-strain genomes for all *Neisseriaceae* representatives available in IMG/M were collected and pairwise ANI were performed again using first the genome of *N. shayeganii* 871^T^ and then that of *P. testudinis* 26B^T^ as “primary reference” genomes. Additional genome comparisons were made with ANI using the BLAST algorithm (ANIb) via the JSpeciesWS online tool [21]. These ANIb comparisons were made between the genomes of HSC-16F19^T^ and those of *N. shayeganii* 871^T^ and *P. testudinis* strain 26B^T^.

## Results

### Morphology and metabolic testing

Morphological features of HSC-16F19^T^ cells and colonies, metabolic characteristics determined at Sierra College, plus influences of temperature, pH, NaCl and oxygen on growth are presented in the species description and summarized in **Table 1**.

**Table 1.** Morphology and Metabolic Features of HSC-16F19^T^ and close relatives.

| Organism | *Cryptokoinomonas orifelis* HSC-16F19<sup>T</sup> | *Neisseria shayeganii* 817<sup>T</sup> | *Neisseria musculi* AP2031<sup>T</sup> | *Neisseria chenwenguii* 10023<sup>T</sup> | *Kingella potus* 3/SID/1128<sup>T</sup> | *Kingella pumchi* CICC 24913<sup>T</sup> | *Kingella bonacorsii* Marsielle-Q4569<sup>T</sup> | *Paralysiella testudinus* 26B<sup>T</sup> | *Stenoxybacter acetivorans* TAM-DN1<sup>T</sup> | *Snodgrassella alvi* wkB2<sup>T</sup> | *Snodgrassella gandavensis* LMG 30236<sup>T</sup> | *Snodgrassella communis* LMG 28360<sup>T</sup> |
|---|---|---|---|---|---|---|---|---|---|---|---|---|
| Cell shape | Rods | Rods | Rods | Cocci | Rods | Rods | Rods | Rods | Rods | Rods | Rods | Rods |
| Cell diameter in µm | 0.7-0.9 | 1.0-1.5 | 0.4 | 0.2-0.9 | ND | 0.3-0.5 | 0.4-0.7 | 0.9-1.1 | 0.5 | 0.4 | 0.8 | 0.8 |
| Cell length in µm | 1.5-2.5 | 2.5-5.5 | 0.5-0.8 | NA | ND | 1.0-2.3 | 1.3-2.6 | 2.9-3.2 | 5.0 | 1.0 | 1.2 | 1.2 |
| Motility | – | – | ND | – | – | – | ND | – | – | – | – | – |
| Colony size in mm | 2-3 | small | 0.5-1.0 | 0.6-1.0 | 1.5-2.0 | 1.5-2.0 | 1.0 | 5.0 | 4.0-5.0 | 1.0 | 0.5 | 0.5 |
| Colony color | Tan | Yel-Gra | ND | Grayish | Yellow | White | Translu | Beige | Multi | White | Beige | Beige |
| Haemolysis | – | – | ND | ND | – | ND | ND | – | ND | – | ND | – |
| Catalase | + | + | ND | + | – | – | – | + | + | + | + | + |
| Oxidase | + | + | pos | ND | + | + | + | + | + | – | – | – |
| Nitrate reduction | + | + | ND | – | – | ND | ND | + | – | + | + | + |
| Nitrite reduction | – | ND | ND | ND | – | ND | ND | ND | – | ND | ND | ND |
| Citrate assimilation | – | – | ND | – | ND | ND | ND | + | – | + | ND | ND |
| Urea hydrolysis | – | – | ND | + | – | – | ND | – | ND | + | pos | – |
| Esculin hydrolysis | – | – | ND | ND | – | – | ND | – | ND | – | ND | ND |
| Gelatin hydrolysis | – | – | ND | ND | ND | ND | ND | – | ND | – | – | – |
| Acid from Glucose | + | – | ND | + | – | + | – | – | ND | – | ND | ND |
| Indole formation | – | – | ND | – | – | – | ND | – | ND | – | + | + |
| H2S production | – | – | ND | ND | ND | ND | ND | – | ND | – | – | – |
| Anaerobic growth | + | + | ND | + | – | – | pos | – | – | w/ – | + | + |
| Temp. range °C | 16-40 | 10-42 | ND | 22-40 | ND | 25-40 | 28-41 | 4.0-37 | 22-37 | ND | 28-40 | 28-40 |
| Temp. optimum °C | 37 | 37 | 37 | 37 | 37 | 37 | 37 | 37 | 30 | 37 | 37 | 37 |
| pH range | 7.0-9.0 | ND | ND | 6.0-8.0 | ND | 6.0-9.0 | 5.5-8.5 | ND | ND | 6.0-6.5 | 4-9* | 4-9* |
| pH optimum | 7.0-8.0 | ND | ND | 7.0 | ND | 8.0 | 7.5 | ND | ND | 6.0-6.5 | 6 | 6 |
| NaCl range | 0.5-1.0 | ND | ND | 0-4.0 | ND | 0-1.0 | 0.5-1.5 | ND | ND | ND | 0-10 | 0-10 |
| NaCl optimum | 0.5 | ND | ND | 1.0 | ND | 0 | 0.5 | ND | ND | ND | 0.5-1.5 | 0.5-1.5 |

In this table, ND = not determined, (+) = positive, (-) = negative. Colony color: Yel-Gra = light yellow to gray; Translu = translucent; Multi = cream center with orange outer portion and blue margin; pH 4-9\* = strain dependent variation. Data for strains other than HSC-16F19<sup>T</sup> obtained from [2,5,11,70–76] from left to right following HSC-16F19<sup>T</sup>.

Metabolic capabilities indicated through API ZYM and API NH strips are presented in the species description and summarized in **Table 2**.

**Table 2.** API ZYM and API NH comparison of HSC-16F19^T^ and close relatives.

| Organisms | *Cryptokoinomonas orifelis* HSC-16F19<sup>T</sup> | *Neisseria shayeganii* 817<sup>T</sup> | *Neisseria musculi* AP2031<sup>T</sup> | *Neisseria chenwenguii* 10023<sup>T</sup> | *Kingella potus* 3/SID/1128<sup>T</sup> | *Kingella pumchi* CICC 24913<sup>T</sup> | *Kingella bonacorsii* Marsielle-Q4569<sup>T</sup> | *Paralysiella testudinus* 26B<sup>T</sup> | *Stenoxybacter acetivorans* TAM-DN1<sup>T</sup> | *Snodgrassella alvi* wkB2<sup>T</sup> | *Snodgrassella gandavensis* LMG 30236<sup>T</sup> | *Snodgrassella communis* LMG 28360<sup>T</sup> |
|---|---|---|---|---|---|---|---|---|---|---|---|---|
| API ZYM |  |  |  |  |  |  |  |  |  |  |  |  |
| Valine-arylamidase | + | – | ND | – | ND | ND | – | + | ND | ND | ND | ND |
| Cystine-arylamidase | + | + | ND | – | ND | – | – | + | ND | ND | ND | ND |
| Acid-phosphatase | + | + | ND | + | ND | ND | + | – | ND | ND | ND | ND |
| Naphtol-AS-BI-phosphohydrolase | + | + | ND | – | ND | + | + | + | ND | ND | ND | ND |
| Leucine-arylamidase | + | + | ND | + | ND | + | + | + | ND | ND | ND | ND |
| Esterzase lipase | + | + | ND | – | ND | ND | + | + | ND | ND | ND | ND |
| Esterase | + | + | ND | – | ND | + | + | + | ND | ND | ND | ND |
| Lipase | – | – | ND | ND | ND | + | – | + | ND | ND | ND | ND |
| Trypsin | – | – | ND | ND | ND | + | – | – | ND | ND | ND | ND |
| Chymotrypsin | – | – | ND | ND | ND | – | – | – | ND | ND | ND | ND |
| Alpha-galactosidase | – | – | ND | ND | ND | – | – | + | ND | ND | ND | ND |
| Beta-galactosidase | – | – | ND | + | – | – | – | – | ND | – | ND | ND |
| Alpha-glucosidase | – | – | ND | – | – | – | – | – | ND | ND | ND | ND |
| Beta-glucosidase | – | – | ND | + | ND | – | – | – | ND | – | ND | ND |
| N-acetyl-beta-glucosaminidase | – | – | ND | ND | ND | – | – | – | ND | ND | ND | ND |
| Alpha-mannosidase | – | – | ND | ND | ND | – | – | – | ND | ND | ND | ND |
| Alpha-fucosidase | – | – | ND | ND | ND | ND | – | – | ND | ND | ND | ND |
| API NH and/or API 50CH or other |  |  |  |  |  |  |  |  |  |  |  |  |
| Penicillinase | + | – | ND | ND | – | – | ND | ND | ND | ND | ND | ND |
| Acid from glucose | + | + | ND | + | – | + | – | – | ND | – | ND | ND |
| Proline-arylamidase | + | – | ND | – | – | – | ND | ND | ND | ND | ND | ND |
| Gamma-glutamyl transferase | + | + | ND | + | + | – | ND | ND | ND | ND | ND | ND |
| Acid from fructose | – | – | ND | + | – | – | – | ND | ND | ND | ND | ND |
| Acid from maltose | – | – | ND | + | – | – | – | – | ND | ND | ND | ND |
| Acid from saccharose/sucrose | – | – | ND | + | – | – | ND | – | ND | ND | ND | ND |
| Ornithine decarboxylase | – | – | ND | ND | – | – | ND | ND | ND | ND | ND | ND |
| urease | – | – | ND | + | – | – | ND | – | ND | + | + | – |
| lipase | – | – | ND | ND | – | + | – | + | ND | ND | ND | ND |
| Alkaline phosphatase | – | – | ND | + | – | – | + | – | ND | ND | ND | ND |
| Beta-galactosidase | – | – | ND | + | – | – | – | – | ND | ND | ND | ND |
| Indole formation | – | – | ND | – | – | – | ND | – | ND | – | + | + |

In this table, ND = not described, (+) = positive, (–) = negative. Data for strains other than HSC-16F19<sup>T</sup> obtained from [2,5,11,70–76] from left to right following HSC-16F19<sup>T</sup>.

### Pigment extraction and analysis

A dark brown, water and ethanol insoluble pigment similar in appearance to synthetic melanin was extracted from HSC-16F19^T^, whereas no pigment could be extracted from the control. Both pigments showed similar absorbance properties with λmax = 196 nm for the synthetic pigment and λmax = 194 nm for the HSC-16F19^T^ pigment (**Fig 1**.). With ESI-MS the pigment of HSC-16F19^T^ showed a prominent signal at m/z of 625.55 which was absent from the culture media control (**Fig 2**.).

**Fig 1.**
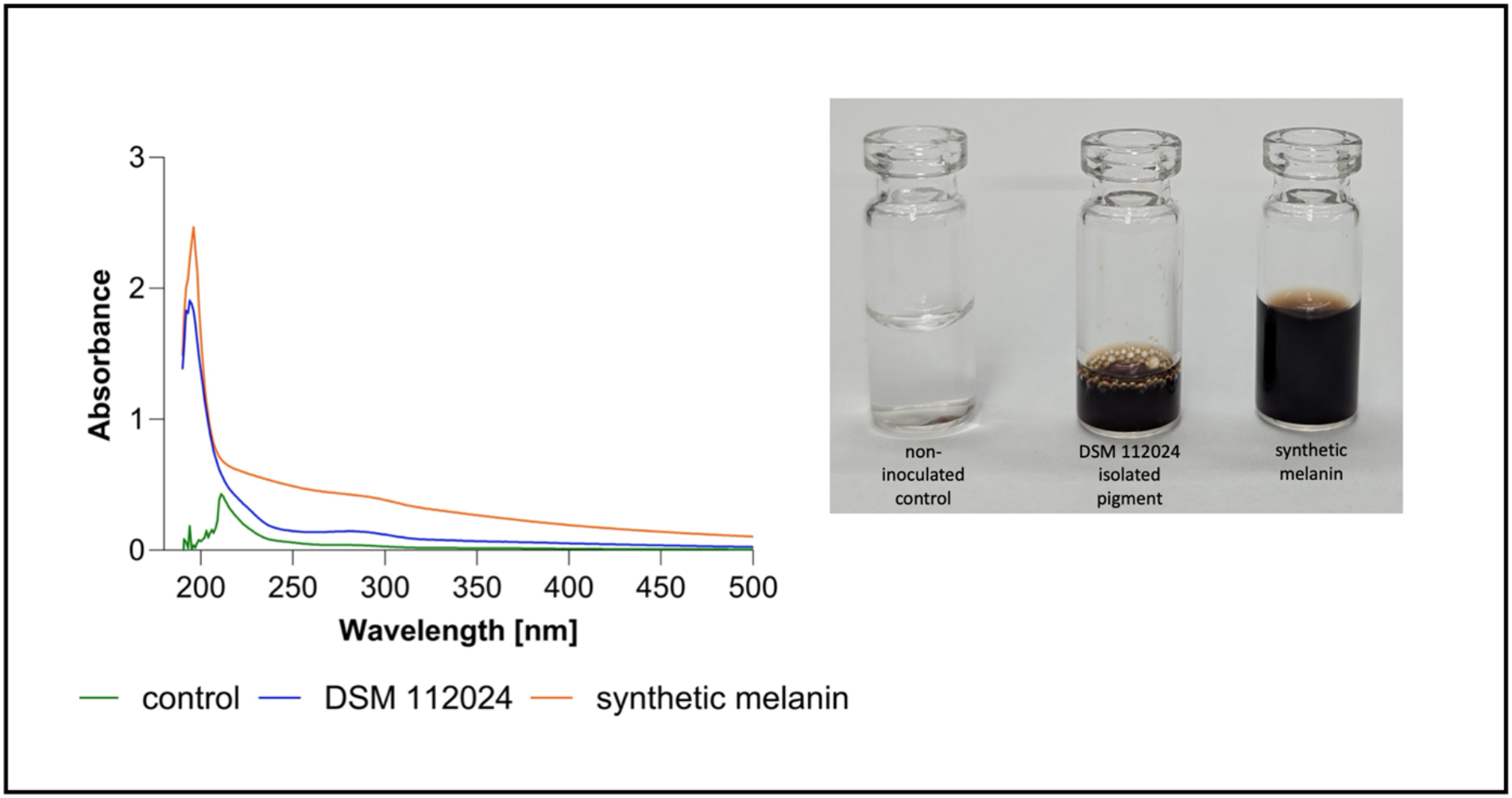
Visual representation of UV-Vis spectrophotometer absorbance data and extracted pigment. The figure includes a visual representation of ultraviolet-visual spectrophotometer absorbance patterns for non-inoculated medium control (green), extracted pigment/potential pyomelanin of HSC-16F19^T^ = DSM 112024 (blue), and synthetic melanin made of tyrosine oxidized using hydrogen peroxide (orange). The inset image (upper right) shows liquid samples of control, extracted pigment, and synthetic melanin in glass containers.

**Fig 2.**
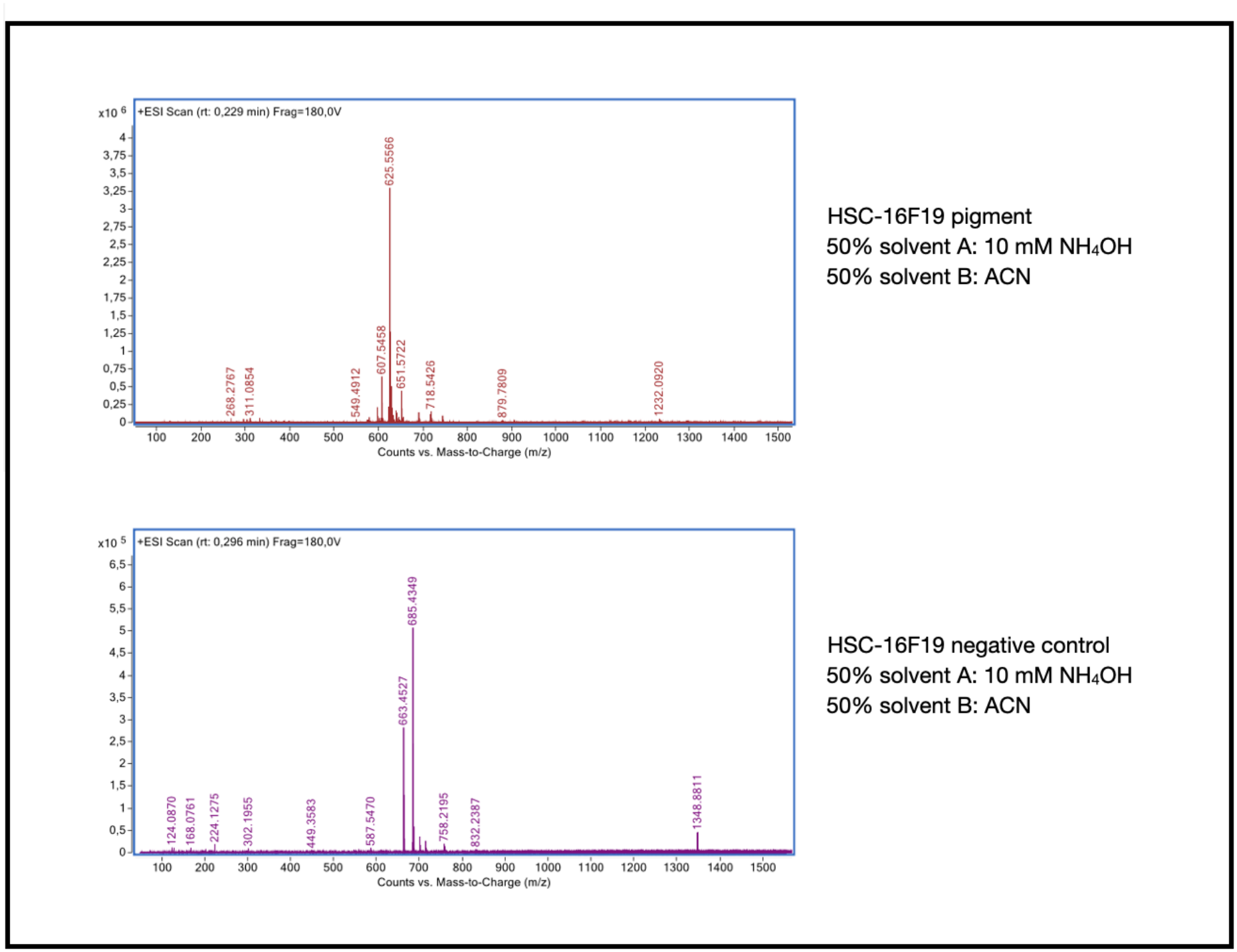
Signal patterns obtained with electrospray ionization mass spectrometry (ESI-MS). The figure shows signal patterns obtained with electrospray ionization mass spectrometry (ESI-MS) in positive ion mode after direct infusion into the ESI source using 10 mM NH_4_OH and acetonitrile (1:1) as solvent. The pattern of HSC-16F19^T^ pigment is in the upper panel, negative control in the lower panel. A signal pattern of synthetic pigment made from tyrosine was not provided.

### Chemotaxonomic analysis

Results of cellular fatty acid, respiratory quinone, polyamine and polar lipid analyses were as provided in the genus description and are presented in **Table 3**. Polar lipid results are also provided in **Fig 3**. The Maldi-Tof analysis yielded neither a species nor a secure genus identification when compared against the Bruker Biotyper database.

**Fig 3.**
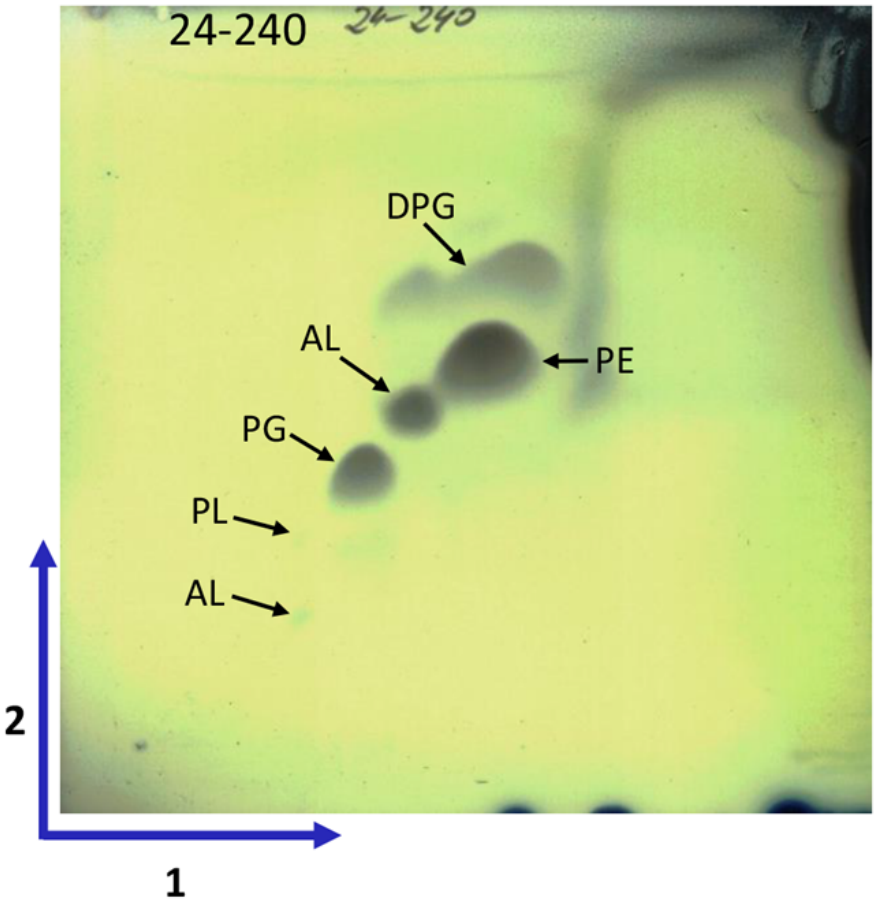
Polar lipid profile of strain HSC-16F19^T^ detected using molybdatophosphoric acid and spray reagents specific for defined functional groups. In this figure, DPG, diphosphatidylglycerol; PE, phosphatidylethanolamine; AL, aminolipid; PG, phosphatidylglycerol; PL, phospholipid. The first direction (1) developed in chloroform:methanol:water, and the second direction (2) developed in chloroform:methanol:acetic acid:water.

**Table 3.**
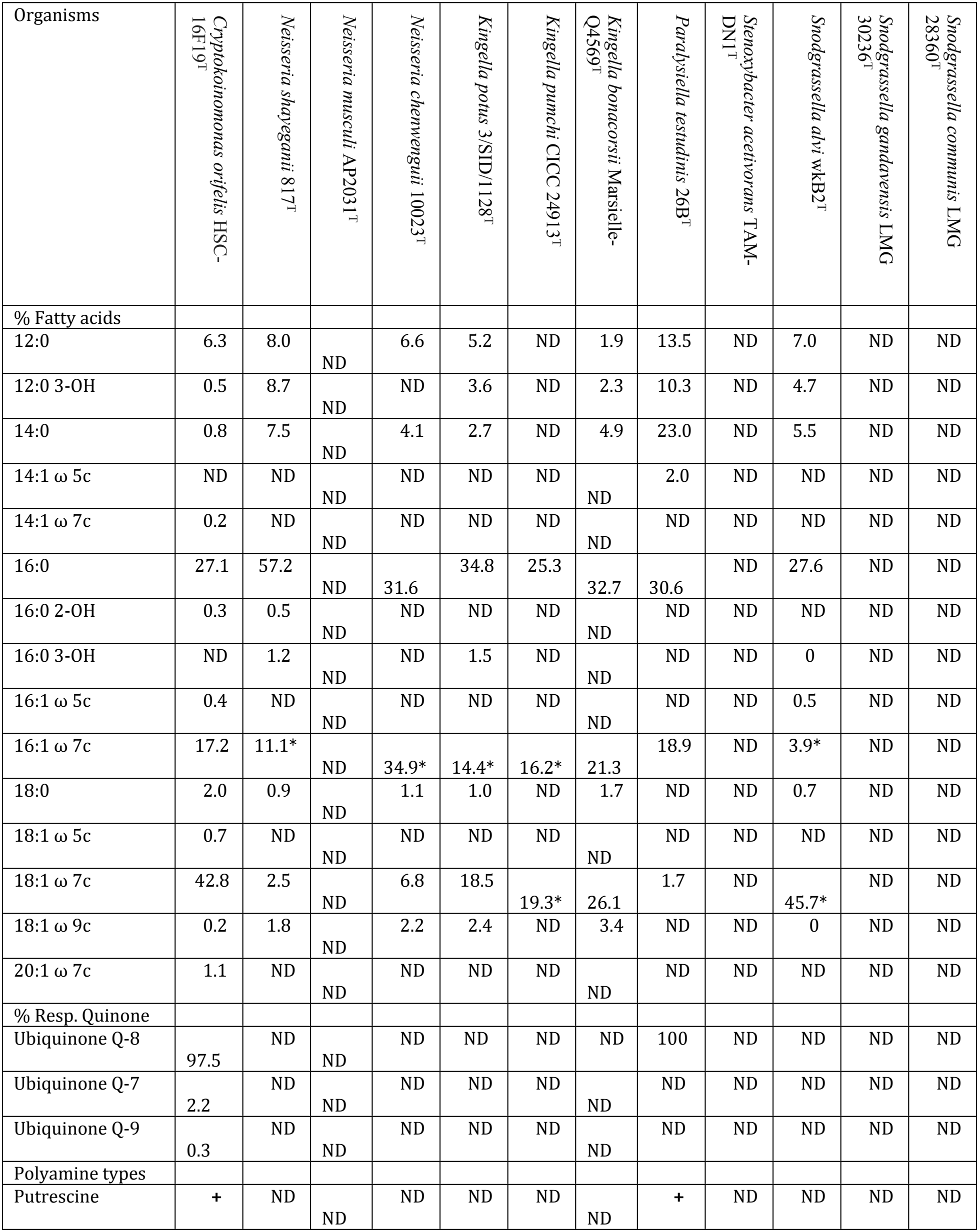
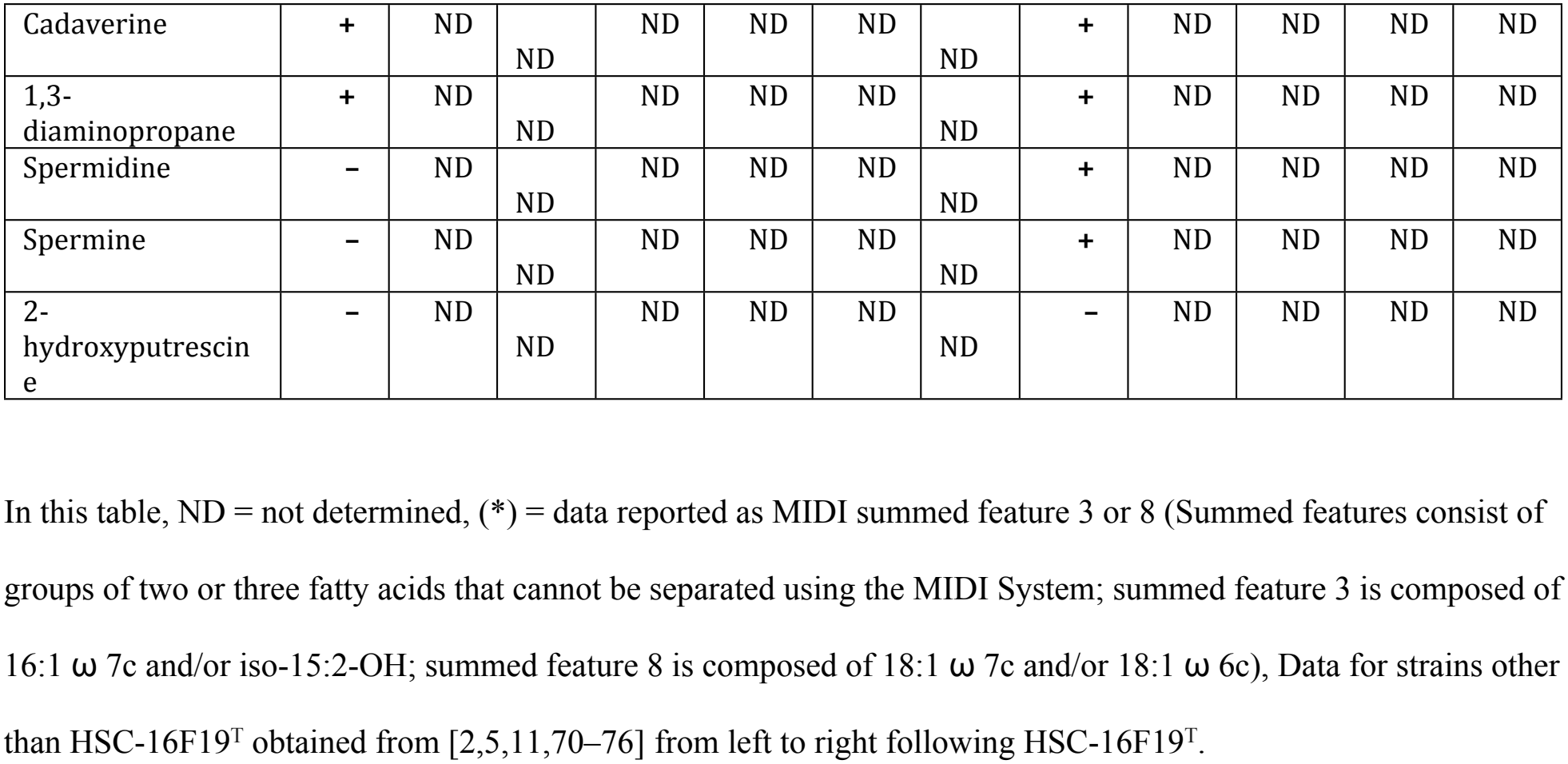
Cellular fatty acids, respiratory quinones and polyamines of HSC-16F19^T^ and close relatives.

### 16S rRNA gene sequence comparison and phylogeny

Results obtained from BLASTn searches of *Neisseriaceae* in multiple NCBI databases plus three obtained from locally conducted BLASTn searches of feline oral microbiome FASTA datasets using the HSC-16F19^T^ 16S rRNA gene as query are presented (**S3 Table)**. The highest identities, >99%, were obtained with three feline-sublingual sequences (9060, 4315, and 5311) obtained from microbiome samples, the first two from a cat experiencing periodontitis and the last from a cat experiencing tooth resorption at the time of sampling. Sublingual sequence numbers are the last four digits of SRA accessions (SRR26282045.9060, SRR262821.4315, and SRR262821.5311) respectively. An additional 2,750 homologs from feline oral microbiomes shared between 98.99% and 98.60% identity with the HSC-16F19^T^ 16S rRNA gene; most of these (2,271), were obtained from buccal mucosa samples. The next highest identities were obtained with feline oral taxon 145 clone TL032 (98.69%) and canine oral taxon 26B clone ZN028 (98.60%). Strains of multiple *Neisseria* species shared identities >97% including *N. canis, N. chenwenguii, N. dentiae, N. dumasiana, N. shayeganii, N. wadsworthii,* and *N. zoodegmatis*, along with *Kingella potus* and *K. pumchi*.

In the 16S ribosomal RNA gene-based tree (**Fig 4**.) the 16S rRNA gene from HSC-16F19^T^ forms a clade with homologs from three feline-sublingual taxa (9060, 4315, and 5311) plus homologs from one canine and one feline oral taxon (268 clone ZN028 and 145 clone TL032) respectively.

**Fig 4.**
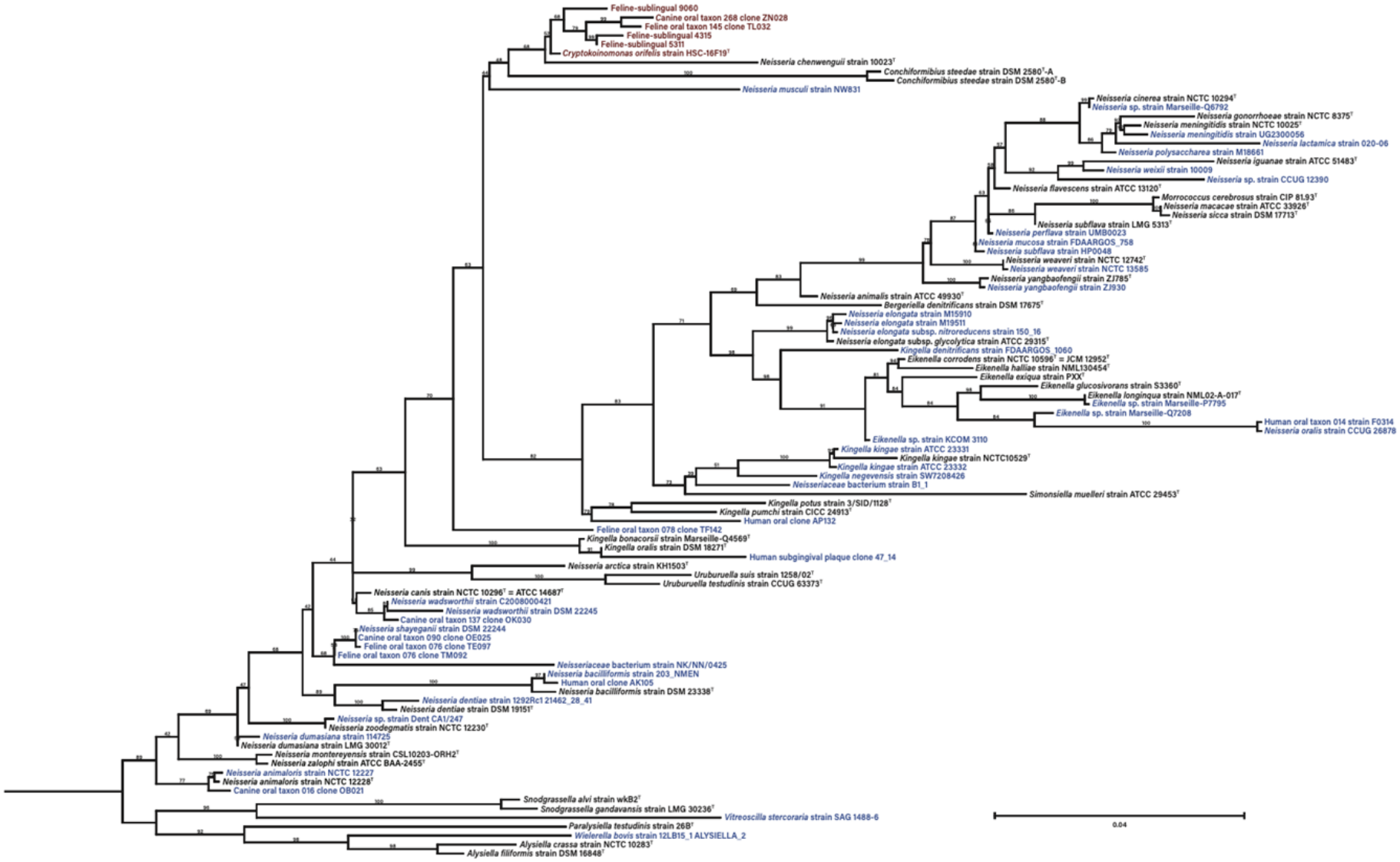
16S rRNA gene-based tree with HSC-16F19^T^, close relatives, and other *Neisseriaceae*. The Figure shows a maximum-likelihood phylogenetic tree based on ninety-five 16S rRNA gene homologs from *Neisseriaceae* representatives; strain HSC-16F19^T^ and close relatives are shown in brown, type strains in black and non-type strains in blue. Bootstrap support values based on 1000 replicates are shown above the branches before nodes.

### Genome composition and mobile genetic elements

The 2.65 Mbp genome of HSC-16F19^T^ generated through IMG/M (99.95% completeness and 0.08% contamination) had a scaffold/contig count of 51 with N50 of 120.8 kb, L50 of 8 and coverage of 566.0x. The DNA G + C content was 57.10%. This genome contained 2,543 predicted CDS of which 2,017 (77.34%) had predicted functions. There were two 16S rRNA gene segments (1450 bp max) and one each 5S and 23S rDNA segments present along with 51 tRNA encoding genes, and three non-coding RNA genes. The 2.66 Mbp HSC-16F19^T^ genome generated through BV-BRC (98.4% completeness and 1.9% contamination) had a contig count of 84 with N50 of 100.2 kb, L50 of 11 and included a nearly-complete (1541 bp) 16S rRNA gene (MT586124.2).

No CRISPR elements were predicted within the IMG/M-generated HSC-16F19^T^ genome, but three CRISPR arrays were predicted by BV-BRC. Additionally, the IMG/M genome was predicted to include at least one plasmid, and six provirus regions; both indicating mobile genetic element (MGE) potential. Contigs with plasmid signature sequences were predicted to encode multiple type IV secretion system components including a type IV coupling protein homolog VirB4 ATPase/IcmB/DotO (MCP2041157.1), plus additional Icm/Dot or Tra homologs as described [77,78]. These are indicative of conjugative mobility and horizontal gene transfer potential. All HSC-16F19^T^ bacterial provirus regions were predicted to originate from *Caudovirales* bacteriophages within the Realm *Duplodnaviria* (double-stranded DNA viruses with HK97 fold major capsid proteins) [79], indicative of bacteriophage-mediated gene transfer via transduction. The HSC-16F19^T^ genome is available within IMG/M as a Level 1 Standard Draft (IMG ID: 2928939027, GOLD Analysis Project ID: Ga0493908). The Whole Genome Shotgun project was deposited at DDBJ/ENA/GenBank under the accession JALJZY000000000 (the version described in this paper is JALJZY010000000). The NCBI assembly accession is GCA_024171525.1, under BioProject PRJNA797461, BioSample SAMN25026408; the SRA accession is SRX13914902.

### Potential for melanin biosynthesis

The HSC-16F19^T^ genome was predicted to encode four proteins involved in catalyzing HGA biosynthesis potentially resulting in pyomelanin formation; three were homologs of aspartate aminotransferase superfamily proteins, while one was an oxygenase family homolog. The aspartate aminotransferase superfamily homologs included ones annotated as TyrB (MCP2041593.1), AspAT or AspC (MCP2039753.1) and HisC2 (MCP2039871.1). These are reported as Fold-type 1 pyridoxal phosphate (PLP)-dependent enzymes [80,81], that share conserved structural features and exhibit substrate promiscuity [82]. The oxygenase homolog predicted, HppD (MCP2040062), is reported to be a non-heme, iron-containing, alpha-keto acid-dependent oxygenase family member; however, unlike other family members HppD does not utilize alpha-ketoglutarate and incorporates both atoms of dioxygen into its product HGA [83]. No HmgA or tyrosinase family homologs were predicted as being encoded by the HSC-16F19^T^ genome.

### Metagenome Analyses and Genome-based Phylogeny

The HSC-16F19^T^ genome shared high levels of sequence identity (based on containment scores from the Branchwater Metagenome Query) with data from five metagenomes including caprine gut BioSamples SAMN33230169 and SAMN33230172 (SRR23387602 and SRR23387578), ovine saliva BioSample SAMN35719488 (SRR24915806), tapirine saliva BioSample SAMN35719515 (SRR24915826), and grassland soil BioSample SAMN15721495 (SRR12918224). De novo assembly of these metagenomes generated multiple high quality MAGs; however, although several of these were identified as *Neisseraceae* species, when analyzed phylogenetically (data not shown), no sister taxa to HSC-16F19^T^ were found. The kaiju classification of metagenome contigs showed all five samples included some that were taxonomically assigned to HSC-16F19^T^ and that contigs from sheep saliva contained the greatest number of bases. A total of 1,008,565 bases in 312 contigs from this metagenome were assigned to HSC-16F19^T^. When extracted and merged, these contigs formed a bin designated *Ovis* saliva MAG1 that was found to be 33.92% complete via CheckM, and share 92.32% ANI with HSC-16F19^T^.

In the phylogenetic tree presented (**Fig 5**.), HSC-16F19^T^ and *Ovis* saliva MAG1 are sister taxa and their small clade is sister to a larger clade containing three *Snodgrassella* species, *Stenoxybacter acetivorans* DSM 19021^T^ and *P. testudinis* 26B^T^. All nodes have 100% Bootstrap support.

**Fig 5.**
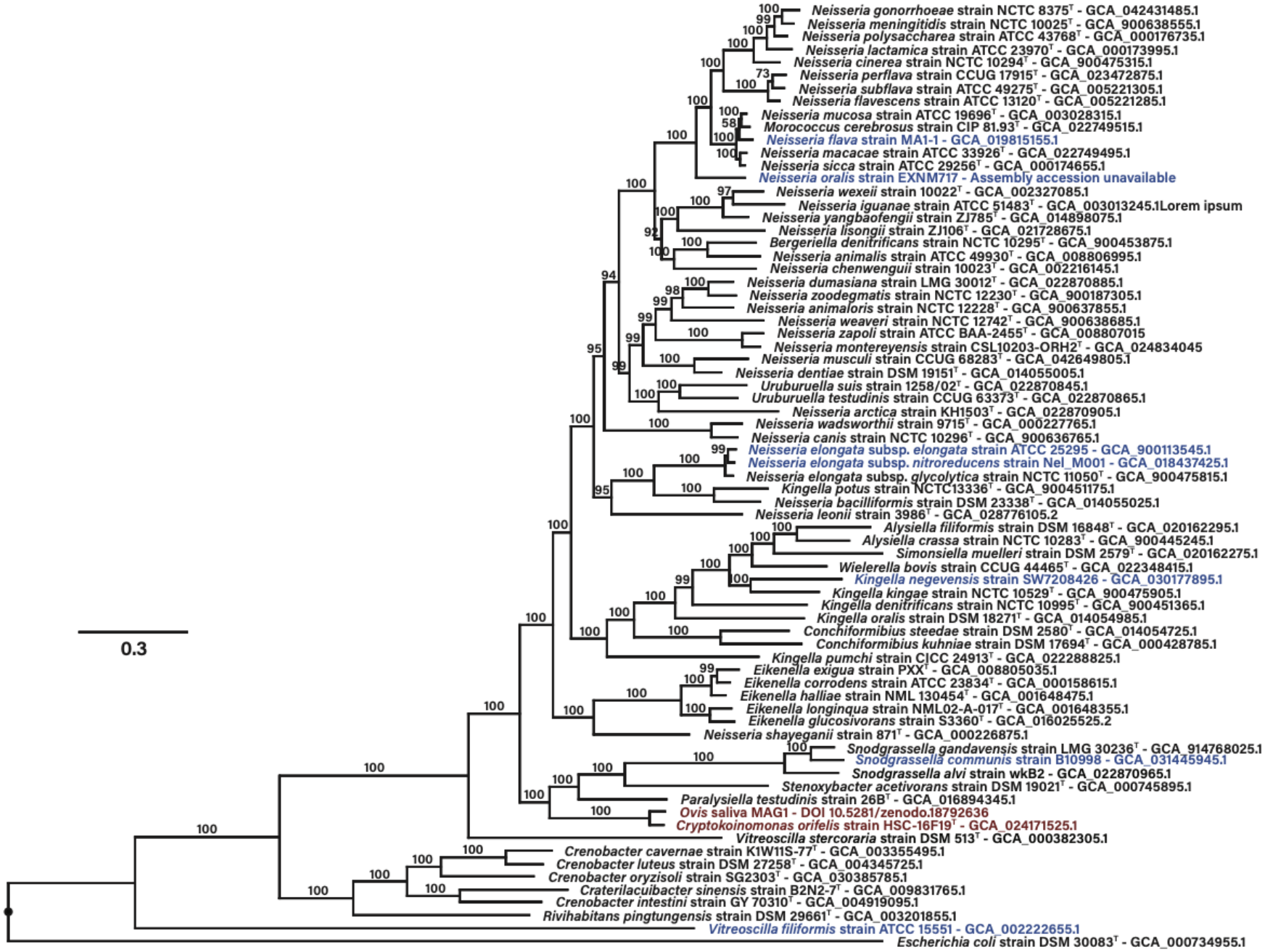
Genome-based phylogenetic tree of HSC-16F19^T^, *Ovis* saliva MAG1 and other *Neisseriaceae*. This maximum-likelihood phylogenetic tree shows relatedness of HSC-16F19^T^ and *Ovis* saliva MAG1 (brown) to seventy representatives of the family *Neisseriaceae* (type strains in black and non-type in blue). *E. coli* strain DSM 30083 was used as an outgroup. Phylogeny was inferred within BV-BRC and based on the comparison of 100 putatively orthologous protein/gene sequences (42,721 amino acids and 128,163 nucleotides) from 73 genomes. Bootstrap values based on 100 rounds of “rapid” bootstrapping within RAxML v.8.2.12 are given above branches before nodes.

### Genome Relatedness Indices - dDDH, AAI, POCP, MiSI, GTDB taxonomy and ANIb

The highest digital DNA-DNA hybridization (dDDH) value (formula d4) obtained for HSC-16F19^T^, was 49.0% with a confidence interval (C.I.) of 46.4-51.6%, in comparison to *Ovis* saliva MAG1. The next highest values, 23.9% (C.I. = 21.6-26.4%) and 23.7% (C.I. = 21.4-26.2%) were obtained with the comparison of HSC-16F19^T^ to *Snodgrassella alvi* wkB2^T^ and *Neisseria shayeganii* 871^T^ respectively. All other values were 23.0% or lower. The highest AAI value, 94.4% was obtained when comparing HSC-16F19^T^ to *Ovis* saliva MAG1. The next highest AAI value 75.43% was for the HSC-16F19^T^ vs. *Paralysiella testudinis* 26B^T^ comparison, while 71.25% AAI, 70.35% AAI and 68.25% AAI were obtained with HSC-16F19^T^ vs. *N. shayeganii* 871^T^, *Stenoxybacter acetivorans* DSM 19021^T^, and *Snodgrassella alvi* LMG 28360 pairs, respectively. POCP values obtained for the same pairs were 51.2% (though 87% of the MAGs proteins (1031 of 1180) had a match in HSC-16F19^T^), 61.04%, 61.47%, 51.67%, and 51.46% respectively.

In addition to the 92.32% Fast ANI shared by HSC-16F19^T^ and *Ovis* saliva MAG1, the HSC-16F19^T^ genome shared highest ANI and AF values with *N. shayeganii* 871^T^ (79.28%/AF = 40.91%), and *P. testudinis* 26B^T^ (79.02/AF = 46.22%). Within IMG/M the HSC-16F19^T^ MiSI cluster type was “singleton”, indicating it did not meet the required ANI and AF values (>96.5% ANI and >60% AF) to cluster with any other *Neisseriaceae* genome in the system. The GTDB taxonomy indicated strain HSC-16F19^T^ was a member of the family *Neisseriaceae* but no genus or species classification was provided.

The highest ANI and AF values obtained when comparing *N. shayeganii* 871^T^ to *Neisseriaceae* type-strain genomes were from *Eikenella longinqua* NML02-A-017^T^ (79.51%/AF = 48.83%), while the highest values obtained when comparing *P. testudinis* 26B^T^ to *Neisseriaceae* type strain genomes were from *Uruburuella suis* DSM^T^ 17474 (78.85%/AF = 44.99%). The ANIb results obtained when comparing HSC-16F19^T^ to genomes having the highest MiSI values were 77.12% and 77.09% (alignments 42.55% and 39.45%) with *P. testudinis* 26B^T^, and 76.12% and 76.08% (alignments 35.84% and 39.37%) with *N. shayeganii* 871^T^.

## Discussion

### Morphological and metabolic comparison of strain HSC-16F19^T^ to related strains

Cells of HSC-16F19^T^ and “closely-related” *Neisseriaceae* are mostly rod-shaped, but vary in size and proportion. Cultural characteristics and growth requirements of these strains also differ (**Table 1**.). HSC-16F19^T^ produces both catalase and cytochrome C oxidase, distinguishing it from catalase-negative *Kingella* strains and oxidase-negative *Snodgrassella* strains. In morphology and metabolism, HSC-16F19^T^ most resembles *N. shayeganii* 817^T^, but HSC-16F19^T^ forms a diffusible pigment and acid from glucose while *N. shayeganii* does not. Metabolic features of *P. testudinis* 26B^T^ and HSC-16F19^T^are also similar; but, *Paralysiella* can assimilate citrate while HSC-16F19^T^ cannot and is not capable of anaerobic growth, while HSC-16F19^T^ is. Metabolic data were not available for multiple strains considered phylogenetically-related, and this was challenging for comprehensive comparison (**Table 1**.).

Metabolic capabilities determined with API ZYM and API NH strips were useful for distinguishing HSC-16F19^T^ from *N. shayeganii* 871^T^ and *P. testudinis* 26B^T^, close relatives as indicated by MiSI and ANIb results. Strain HSC-16F19^T^ demonstrated valine-arylamidase, proline-arylamidase and penicillinase activity that *N. shayeganii* 871^T^ did not. In addition, it demonstrated acid phosphatase activity and the ability to form acid from glucose that *P. testudinis* 26B^T^ did not, while *P. testudinis* 26B^T^ showed lipase and alpha-galactosidase activity that HSC-16F19^T^ did not (**Table 2**.).

### Chemotaxonomic comparisons

Cellular fatty acids (**Table 3**.) were most significant for distinguishing HSC-16F19^T^ from similar *Neisseriaceae* as no pattern was an exact match. The most abundant fatty acid of HSC-16F19^T^ (18:1 ω7c = 42.8%) was detected at much lower levels (2.45% and 1.7%) in *N. shayeganii* 817^T^, and *P. testudinis* 26B^T^, respectively. The amount of 16:0 (27.1% in HSC-16F19^T^) was higher (57.15% and 30.6%) in *N. shayeganii* 817^T^, and *P. testudinis* 26B^T^, respectively. The fatty acid pattern of HSC-16F19^T^ was most similar to that of *Snodgrassella alvi* wkB2^T^, but it was not identical and the most abundant form, C 18:1 ω7c, could not be confirmed in *S. alvi* as it was reported as “summed feature 3”. In addition, the amount of C 16:1 ω7c in HSC-16F19^T^ was more than four times that found in the *S. alvi* (17.2% vs. 3.85%). The respiratory quinone ubiquinone Q-8 was identified as the predominant or only respiratory quinone present in HSC-16F19^T^ and *P. testudinis* 26B^T^, and has been reported as consistent among the *Neisseriaceae* [75]. Polar lipid profiles, when available, tended to show phosphatidylglycerol, diphosphatidylglycerol and phosphatidylethanolamine as predominant. Since this pattern was reported for *P. testudinis* 26B^T^ [2], *Kingella pumchi* 18B16333^T^ [72], and the more distantly related *Craterilacuibacter sinensis* B2N2-7^T^ [84], and *Aquella oligotrophica* P08^T^ [85], it is also likely consistent across the family. Although polyamine data was only available for two representatives, it does indicate HSC-16F19^T^ is unlike *Paralysiella* in that *P. testudinis* 26B^T^ forms spermidine and spermine, while HSC-16F19^T^ does not (**Table 3**.).

### Evidence of Pyomelanin

Pigment analyses and genome interrogation provided evidence suggesting HSC-16F19^T^ formed pyomelanin, but pigment identity was not confirmed. HSC-16F19^T^ formed a dark brown, water and ethanol insoluble pigment when grown in BHI/M125 supplemented with 1 g/l L-tyrosine. The extracted pigment, resolved in 1 M NH_4_OH, showed UV-Vis spectrophotometer absorbance properties similar to synthetic melanin, but electrospray ionization mass spectrometry (ESI-MS) signal patterns obtained with these two pigments were not similar to one-another nor to patterns reported for pyomelanin previously [32]. Four homologs of proteins involved in homogentisic acid (HGA) biosynthesis in *Aeromonas media* WS, *Pseudomonas aeruginosa* PA14 and *Legionella pneumophila* 130b were predicted in HSC-16F19^T^, and no homologs of homogentisate 1,2-dioxygenase (HmgA). HmgA converts HGA to maleylacetoacetate, and multiple studies attribute HGA accumulation and pyomelanin formation to HmgA inactivation or loss [48,86,87]. As the HSC-16F19^T^ genome reported here was not predicted to encode an HmgA homolog, this is consistent with HGA accumulation, autooxidation to BQA and self-polymerization of BQA forming pyomelanin; therefore, it is plausible HSC-16F19^T^ can form HGA. Extraction of HGA from culture supernatants and comparison with an authentic homogentisic acid standard by high performance liquid chromatography (HPLC) and LC–MS, ideally supported by nuclear magnetic resonance (NMR) [24,88] would confirm whether the pigment derives from HGA.

### 16S rRNA gene BLAST comparison and phylogeny

A 1541 bp 16S rRNA gene sequence from HSC-16F19^T^ shared >99% identity with three homologs from uncultured bacteria found in two of thirty-two cats from a feline oral microbiome study [34]. In addition, it shared >98% identity with over 2,700 homologs from feline oral microbiome surveys [34,89] and one homolog from a canine microbiome survey [90]. As four feline and one canine sequence shared a clade with HSC-16F19^T^ in the 16S rRNA Gene-based Tree (**Fig 4**.) they plausibly represent uncultured strains of the same genus, and possibly the same species.

Despite difficulties associated with 16S rRNA gene phylogenies, they have provided valuable insights and are still used extensively to infer evolutionary relationships among *Neisseriaceae* [71,72,91–93]. Certain features of the ribosomal RNA gene-based tree are consistent with those presented by other authors, e.g., the close association of *Neisseria sicca* and *N. macacae*, the proximity of *N. dentiae, N. canis, N. wadsworthii,* and *N. shayeganii* to one another and the division of *Neisseria* clusters by *Morococcus, Bergeriella* and *Uruburuella* species [14,71].

Given that most GenBank entries showing ≥97% sequence identity with the HSC-16F19^T^ 16S rRNA gene were annotated as *Neisseria* species, it could be argued HSC-16F19^T^ represents a novel *Neisseria* species. However, although 97% 16S rRNA gene sequence identity is frequently used as a cutoff for species, recent findings indicate phylogenies generated from 16S are inadequate to differentiate *Neisseria* taxonomically [15]. Analyses with single loci, such as 16S, poorly differentiate *Neisseria* species due to distortions resulting from low resolution and horizontal gene transfer [94]. It has been suggested that within the family *Neisseriaceae*, 16S rRNA gene sequence comparison is an outdated method, as are AAI and POCP, as their threshold values were correlated to 16S [69].

### Genome-based phylogeny and proposed reclassifications

In the maximum likelihood genome-based phylogenetic tree (**Fig 5**.), HSC-16F19^T^ formed a clade separate from *Neisseria, Eikenella*, and *Kingella* species. Within this clade, HSC-16F19^T^ and *Ovis* saliva MAG1 are sisters, and their small clade is sister to a group comprising three other genera, with *P. testudinis* 26B^T^, *Stenoxybacter acetivorans* DSM 19021^T^, and three *Snodgrassella* species (*S. alvi* wkB2^T^, *S. gandavensis* LMG 30236^T^ and *S. communis* B10998) branching successively (all nodes received 100% bootstrap support). The sum of the branch lengths between HSC-16F19^T^ and its nearest neighbor, *P. testudinis* 26B^T^ (0.72 substitutions per site), was more than twice the greatest distance among *Snodgrassella* species (0.16-0.32) and approached the distance separating recognized genera, *Paralysiella, Stenoxybacter* and *Snodgrassella*, from one another (0.87-1.10). These results support placing HSC-16F19^T^ outside *Neisseria* and *Paralysiella*, and in a distinct genus.

Taxonomic inconsistencies evident in other parts of the tree, e.g., separation of *N. shayeganii* strain 871^T^ = DSM 22246^T^ from other *Neisseria* species and division of *Neisseria* clades by *Morococcus*, *Bergeriella*, *Kingella* and *Uruburuella* species, indicate a need for reorganization within the *Neisseriaceae*. Recently, with the description of *Neisseria leonii,* authors proposed the reunification of *Bergeriella denitrificans* and reclassification of all *Uruburuella suis, U. testudinis*, *K. potus* and *Morococcus cerebrosus* as *Neisseria* species and that *N. shayeganii* be reclassified as an *Eikenella* species based on phylogenies generated with the GTDB bac120 gene set [16]. The phylogenetic analysis reported in the Genome-based Tree (**Fig 5**.) supports these proposed reclassifications.

### Genome Relatedness Indices - dDDH, AAI, POCP, MiSI and ANIb in genus demarcation

The proposed species demarcation value of >70% dDDH [17], clearly supports the hypothesis that HSC-16F19^T^ represents a novel species as dDDH comparisons of this strain to characterized *Neisseriaceae* type strains provided values consistently below 24%. Additionally, the dDDH values of 23.9%, 23.7%, 22.6% and 20.1% obtained when comparing HSC-16F19^T^ to *Snodgrassella alvi* wkB2^T^, *Neisseria shayeganii* 718^T^, *Paralysiella testudinis* 26B^T^, and *Stenoxybacter acetovorans* DSM 19021^T^, respectively (with *Conchiformibius*, *Eikenella*, *Kingella* and *Uruburuella* species between), confirms dDDH provides no genus-level information. The dDDH value of 49.0% obtained when comparing HSC-16F19^T^ to *Ovis* saliva MAG1 (plus dDDH results from comparing it to numerous type strains) supports describing the MAG as representing a separate species as well.

If genus delineation thresholds of AAI >60-65% and POCP >50% were applied [95], HSC-16F19^T^ and *Ovis* saliva MAG1 clearly represent members of the same genus; however, both could also represent members of any genus sharing their clade in the whole genome-based tree (*Paralysiella*, *Stenoxybacter*, or *Snodgrassella*) or *Neisseria* (**Fig 5**.). Additionally, if those genus delineation thresholds were applied, it would be necessary to combine all the above named genera into one. AAI is a more reliable protein-based index than POCP for genus demarcation within different families, but AAI thresholds ranging from 60 to 85% for genus delineation are potentially correct [95]. AAI analysis has been reported to resolve clear genus-level groupings within the family *Neisseriaceae*, with proposed thresholds of approximately 71–72% effectively delineating the genera *Neisseria* and *Eikenella* [16]. However, given the limited genomic representation of environmental lineages within *Neisseriaceae* (compared to clinical isolates), such strict thresholds should be considered dataset-dependent and provisional, rather than universally applicable criteria for genus delineation.

The Microbial Species Identifier (MiSI) method of comparison functioning in IMG/M is most applicable to species demarcation where algorithm thresholds are bidirectional ANI ≥ 96.5%/AF ≥60%. As AF values obtained when comparing HSC-16F19^T^ to other *Neisseriaceae* in IMG/M were well below 60%, the ANI values are potentially meaningless, but still suggest HSC-16F19^T^ is not a member of any characterized species present. If the combinations of ANI and AF values obtained when using *N. shayeganii* 871^T^ and *P. testudinus* 26B^T^ as “primary references” were considered “genus demarcation values” as described [69], then HSC-16F19^T^ might represent a new member of *Neisseria* or *Paralysiella*. However, in contrast to the findings of Barco et al., within the family *Neisseriaceae* genus boundaries are much less well-defined. For example, intra-genus MiSI values for *N. gonorrhoeae* DSM 9188^T^ ranged from 99.76%/AF = 95.01% (with *N. gonorrhoeae* MU_NG17) to 76.3143%/AF = 33.88% (with *Neisseria zalophi* ATCC BAA-2455^T^). Comparing genomes from core members of the genus *Neisseria*, and using ANI based on the BLAST algorithm (ANIb) through the JSpeciesWS online tool [21], Busse et al. determined 81% ANIb to be more applicable as a demarcation of genera within the family *Neisseriaceae* than ANI values obtained using “primary reference” strains [2]. The ANIb values obtained when comparing HSC-16F19^T^ to *N. shayeganii* 871^T^ and *P. testudinus* 26B^T^ were below 78% which supports the hypothesis that HSC-16F19^T^ is not associated with any established genus within the family, and encouraged us to propose a new one.

### Metagenome analyses

Initial results obtained from de novo assembly of metagenome reads and reference-independent binning methods [54], indicated no close relatives of HSC-16F19^T^ existed in ovine or tapirine saliva, or caprine gut metagenomes, but this may have been due to close relatives of HSC-16F19^T^ being present in low relative abundance in these environments which might limit assembly bin quality and completeness [96]. Fortunately, phylogenetic binning of ovine saliva contigs using Kaiju [57], allowed for the identification of a 312-contig MAG (1.0 Mb) sharing 92.3% ANI with HSC-16F19^T^. The discovery of *Ovis* saliva MAG1 indicated distinct species within a common genus exist in both feline and ovine saliva. These results suggest intra-genus taxa may be associated with both carnivore and herbivore oral microbiomes, but present in numbers too low for detection using traditional assembly and binning methods.

## Conclusion

Data obtained through multiple services applying a variety of metrics support the hypothesis that cat mouth isolate HSC-16F19^T^ represents a novel taxon. Within IMG/M, GTDB-Tk assigned HSC-16F19^T^ to the lowest rank it could place the genome within and halted at *Neisseriaceae,* meaning it found no existing genus with boundaries accommodating the strain [22]. Genome relatedness indices including dDDH, AAI, POCP, ANI and ANIb clearly place HSC-16F19^T^ outside any characterized species within the *Neisseriaceae*, and ANIb metrics support assigning HSC-16F19^T^ to a novel genus [2]. Within the *Neisseriaceae*, genus demarcation boundaries determined by AAI and POCP analyses remain variable [95], but do not exclude assigning HSC-6F19^T^ to a novel genus. Our whole genome-based phylogenetic tree (**Fig 5**.) provides the strongest evidence supporting the hypothesis that HSC-16F19^T^ represents a novel genus within the *Neisseriaceae*, and *Ovis* saliva MAG1 represents an uncultured species in that same genus.

Strain HSC-16F19^T^ was isolated from a cat mouth, three uncultured taxa sharing >99% 16S rRNA gene sequence identity, and over 2,700 homologs sharing ≥98.60% identity with the same gene were recovered from domestic cats sampled [34]. This plus 16S rRNA gene sequence phylogeny suggests the lineage is common within feline oral microbiomes. That representative genomes were not recovered from metagenomes using traditional assembly and binning methods, suggests HSC-16F19^T^-like organisms are low-abundance members of oral microbiomes [96,97]. Being host-associated is not unique to *Neisseriaceae*, but to our knowledge, no other *Neisseriaceae* form pyomelanin. Strain HSC-16F19^T^ forms a diffusible coffee-brown pigment on BHA and in tyrosine supplemented BHI, four homologs of proteins involved in HGA biosynthesis in other species were predicted in HSC-16F19^T^, and no homolog of homogentisate 1,2-dioxygenase. This is consistent with the accumulation of HGA, subsequent BQA formation, and its auto-oxidation to pyomelanin. It is plausible, therefore, that HSC-16F19^T^ forms pyomelanin, and that additional studies focused on isolating pyomelanin-forming cat-mouth isolates will reveal other close relatives of HSC-16F19^T^.

The most relevant and up-to-date comparative genomics and metagenomics methods, along with traditional methods, have been utilized here to classify strain HSC-16F19^T^ and related taxa. Whole-genome-based phylogenetic tree data (**Fig 5**.), strongly support proposing HSC-16F19^T^ and the uncultured *Ovis* saliva MAG1 as representatives of a novel genus within the family *Neisseriaceae* where morphological, metabolic and chemotaxonomic data indicate the isolate belongs. Because HSC-16F19^T^ was “hidden” in terms of being genomically novel, but common as indicated by culture-independent methods revealing many additional members in feline oral cavities, the name proposed is *Cryptokoinomonas orifelis*.

### DESCRIPTION OF *CRYPTOKOINOMONAS* GEN. NOV

*Cryptokoinomonas* (Cryp.to.koi.no.mo’nas. Gr. masc. adj. *kryptos*, hidden; Gr. masc. adj. *koinos*, common; Gr. fem. n. *monas*, a unit, a monad; N.L. fem. n. *Cryptokoinomonas*, a hidden, common unit).

Cells are rod-shaped (bacilli), Gram-negative (KOH-positive), non-sporing and non-motile. Facultative anaerobic, positive for catalase, oxidase, glucose fermentation, starch hydrolysis and reduction of nitrate to nitrite. Most abundant fatty acids are 18:1 w7c, 16:0, and 16:1 w7c. Predominant polar lipids are diphosphatidylglycerol, phosphatidylethanolamine and phosphatidylglycerol. Prominent respiratory quinone is ubiquinone Q-8. Most abundant polyamines are putrescine and cadaverine. The G + C content of the type strain of the type species is 57.10%. The type species is *Cryptokoinomonas orifelis*.

### DESCRIPTION OF CRYPTOKOINOMONAS ORIFELIS SP. NOV

*Cryptokoinomonas orifelis* (o.ri.fe’lis. L. neut. n. *os*, mouth; L. fem. n. *feles*, cat; N.L. gen. n. *orifelis*, of the mouth of a cat).

Cells are Gram-negative (KOH-positive), non-sporing, non-motile and rod-shaped (bacilli), 0.7-0.9 X 1.5-2.5 μm. Colonies are circular, entire, low-convex, smooth-shiny, semi-translucent and tan-colored, but produce a darker, coffee-brown, diffusible pigment over time. Mature colonies are typically 2-3 mm in diameter after 48 hours under optimal conditions. Grow well on brain heart agar and sheep blood agar (without haemolysis), plus brain-heart infusion (BHI), DSMZ medium M215 and M693. Facultative anaerobic capable of glucose fermentation after extended incubation, oxidase and catalase-positive, capable of starch hydrolysis and reduction of nitrate to nitrite. Negative for citrate utilization, nitrite reduction, urea, gelatin and esculin hydrolysis, indole and hydrogen sulfide formation (SIM), plus acid-formation and acetylmethylcarbinol-formation (MR-VP). In the API ZYM analysis, positive for valine-arylamidase, cystine-arylamidase, acid-phosphatase, naphtol-AS-BI-phosphohydrolase, leucine-arylamidase, esterase lipase and esterase. Negative for lipase, trypsin, chymotrypsin, alpha and beta-galactosidase, alpha and beta-glucosidase, N-acetyl-beta-glucosaminidase, alpha-mannosidase and alpha-fucosidase. In the API NH analysis positive for penicillinase, acid from glucose (after 24 hours), proline arylamidase and gamma-glutamyl transferase activity. Acid not produced from fructose, maltose or saccharose/sucrose. Negative for ornithine decarboxylase, urease, lipase, alkaline phosphatase, beta-galactosidase and indole formation. Growth occurred in 0.5% and 1% NaCl but not in 2% or above. Optimal pH is pH 7-8, minimal growth occurs at pH 9. Growth does not occur at pH 6 or below or at pH 10. Optimum growth temperature is 37 °C, but growth also occurs at 40 °C and 28 °C, weak growth occurs at 22 °C and 16 °C, but growth does not occur at 10 °C or 45 °C. Capable of anaerobic growth given extended period of incubation (12 days). The type strain is HSC-16F19^T^ (=DSM 112024^T^ = NRRL B-65578^T^), and was isolated from the oral cavity of a domestic cat (*Felis catus*) in Rocklin, California, USA.

## Acknowledgements

We wish to thank the following individuals: Katelyn McLaughlin: //orcid.org/0009-0007-3736-7091, former Sierra College microbiology student, for her work in maintaining the host organism plus culturing bacterial strain HSC-16F19^T^; Dr. Aharon Oren, professor emeritus Department of Plant and Environmental Sciences, The Alexander Silberman Institute of Life Sciences, The Hebrew University of Jerusalem, Israel, for his assistance with etymology; Dr. Rebecca Wattam, Research Associate Professor, University of Virginia, USA, for her assistance with BV-BRC application; and Dr. Rehka Seshadri, U.S. DOE Joint Genome Institute, Lawrence Berkeley National Laboratory, USA, for reading through the manuscript and providing input.

The genome of HSC-16F19^T^ (proposal DOI: https://doi.org/10.46936/10.25585/60001193) was generated by the US Department of Energy, Joint Genome Institute (JGI) (https://img.jgi.doe.gov/), a DOE Office of Science User Facility that is supported by the Office of Science of the US Department of Energy operated under contract no. DE-AC02-05CH11231.

A second assembly of the HSC-16F19^T^ genome was generated by the Bacterial and Viral Bioinformatics Resource Center (BV-BRC - https://www.bv-brc.org/), which has been funded in whole or in part with federal funds from the National Institute of Allergy and Infectious Diseases, National Institutes of Health, Department of Health and Human Services, under Grant No. U24AI183849 to the University of Chicago.

## Supporting information

**S1 Text. Chemotaxonomic analyses conducted by DSMZ services. (PDF)**

**S2 Dataset. MAFFT alignment of 16S rRNA gene sequences used to generate the 16S rRNA gene-based tree of Fig 4. (FA)**

**S3 Table. BLASTn comparisons between the 16S rRNA gene sequence of HSC-16F19ᵀ and those of other members of the family *Neisseriaceae*. (PDF)**

